# Behavioral States Organize the Reuse of Motor Patterns Under Separable Sensory and Neuromodulatory Control

**DOI:** 10.64898/2026.12.17.774802

**Authors:** Leonard Böger, James W. Lightfoot, Monika Scholz

**Affiliations:** Max Planck Research Group Neural Information Flow, Max Planck Institute for Neurobiology of Behavior – caesar, Ludwig-Erhard-Allee 2, 53175, Bonn, Germany; Max Planck Research Group Genetics of Behavior, Max Planck Institute for Neurobiology of Behavior – caesar, Ludwig-Erhard-Allee 2, 53175, Bonn, Germany

## Abstract

Animal behavior is not simply a sequence of individual actions but is organized into persistent states that shape how animals respond to their environment. How these states are established and maintained, and how their dynamics are regulated by sensory and neuromodulatory signals, remains poorly understood. Here, using large scale datasets of naturalistic, unrestrained foraging behavior, and hidden Markov modeling, we identify three latent behavioral states that organize predatory foraging dynamics in the nematode Pristionchus pacificus. We demonstrate that simpler binary models are insufficient to capture its rich behavioral organization. We find state occupancy and persistence are context-dependent, enabling adaptation of the behavioral repertoire to environmental conditions and the same motor patterns to serve distinct goals, including aggression and food acquisition. Moreover, bioaminergic neuromodulators selectively bias state occupancy and alter the timescales of state persistence revealing distinct neuromodulatory control over behavioral dynamics. Strikingly, sensory and neuromodulatory signals have separable roles in behavioral state regulation. Sensory information is required to initiate specific states, whereas bioamines are necessary for their persistence. Together, these results demonstrate that the initiation and persistence of behavioral states are governed by distinct but complementary mechanisms, providing a framework for understanding the temporal structure of behavior.

## Introduction

How nervous systems organize behavior into persistent states, and how those states are initiated and maintained in response to sensory information and internal needs, remains poorly understood (Devineni et al. 2022; Flavell et al. 2022). Adaptive behavior requires the integration of environmental information with internal physiological states. For example, animals must weigh food availability against nutritional need, or the presence of threats against the drive to mate (Cheriyamkunnel et al. 2021). These internal physiological and motivational conditions shape neural processing and influence both behavioral choice and the persistence of behavioral responses (Flavell et al. 2022).

Typically, internal states can be inferred from persistent patterns within behavioral data, or from stable neuronal dynamics (Flavell et al. 2013; Kato et al. 2015; Marques et al. 2020). A prominent and broadly conserved example of two alternative internal states is observed in foraging behaviors with the balance between exploitation and exploration. Here, animals switch between behavioral modes associated with seeking new opportunities and those exploiting known resources. Similar behavioral modes have been identified in diverse species ranging from nematodes to mice suggesting that the organization of behavior into persistent states may represent a general feature of foraging behavior (Marques et al. 2020; Sternson 2020; Ashwood et al. 2022; Flavell et al. 2022; Oram et al. 2022). Yet animals face multiple competing demands simultaneously and foraging must be balanced against predator avoidance, competition, reproductive opportunity and energy expenditure. The behavioral repertoire that serves these demands is correspondingly rich, and binary frameworks that reduce behavior to the alternation between two states may be insufficient to capture its full organization. Thus, defining the structure of behavioral repertoires, identifying their constituent states, and understanding how environmental information governs transitions between them are outstanding challenges.

Neuromodulatory systems are well positioned to regulate the dynamics and persistence of internal behavioral states as, unlike fast synaptic signaling, neuromodulators can alter circuit function over substantially longer timescales from seconds to multiple minutes (Bargmann 2012; Marder 2012; Barkan et al. 2021; Flavell et al. 2022). Neuromodulators, such as monoamines and neuropeptides can change multiple properties of the target cell, including membrane excitability, vesicle release and synaptic connectivity (Marder et al. 2014). Therefore, the diversity of neuromodulators and their receptors creates a complex signaling network that overlays the canonical synaptic connectome, enabling dynamic reconfiguration of circuit function across behavioral timescales (Diao et al. 2017; Vogt 2020; Gadenne et al. 2022; Ripoll-Sánchez et al. 2023; Salvan et al. 2023; Toker et al. 2025). The presence of specific neuromodulators can alter membership of neurons to specific circuits, for example by potentiating synaptic connections between neurons (Marder et al. 2007) and shifting circuit dynamics into different modes of activity (Dickinson et al. 1990; Flavell et al. 2022). Together, this contributes to the multifunctionality of single neurons and neural populations (Marder et al. 2014; Huang et al. 2023). This combinatorial complexity makes it difficult to assign specific modulators to specific aspects of behavioral-state dynamics. Disentangling these contributions requires systematic perturbation of individual pathways combined with quantitative analysis of state occupancy and transitions (Marder et al. 2007; Eren et al. 2026).

Although internal states shape neural activity and behavior, their underlying dynamics remain inaccessible to direct observation and they must therefore be inferred from observable behavioral sequences (Flavell et al. 2022; Atanas et al. 2023; Safaie et al. 2023). Hidden Markov models (HMMs) provide a principled framework for this inference, capturing regularities in behavioral-state transitions while remaining computationally tractable (Versteijnen et al. 2026). In the nematode *Caenorhabditis elegans*, HMM-based approaches have been used to characterize persistent behavioral states, particularly the binary roaming and dwelling modes associated with exploration and exploitation (Cermak et al. 2020; Flavell et al. 2013). These studies, together with subsequent work identifying the neural and neuromodulatory processes regulating state persistence and transitions, have established *C. elegans* as an important model for investigating the mechanistic basis of behavioral organization (Stern et al. 2017; Ji et al. 2021). Whereas *C. elegans* foraging is well described by a binary exploration-exploitation framework, the distantly related nematode *Pristionchus pacificus* combines microbial feeding with predation and aggressive competition (Flavell et al. 2013; Wilecki et al. 2015; Quach et al. 2022; Eren et al. 2026). This behavioral complexity provides an opportunity to investigate how more diverse behavioral repertoires are organized into distinct latent states and how sensory and neuromodulatory mechanisms shape their dynamics.

Here, we combine large-scale naturalistic behavioral recordings, genetic perturbation of monoaminergic pathways, and hidden Markov modeling to identify three latent states organizing *P. pacificus* foraging. Beyond roaming and dwelling, we identify two functionally distinct predatory states: one in which biting is coupled to feeding and prey consumption, and one in which biting occurs without feeding, consistent with territorial aggression or competitor removal. This distinction reveals that the same motor action can serve different ecological functions depending on the latent state in which it is embedded. State occupancy and persistence are context-dependent, enabling behavioral flexibility across food environments. Targeted sensory-neuron inhibition and biogenic amine perturbations demonstrate distinct and separable mechanisms: sensory inhibition reduces state entry without affecting persistence, whereas bioamine perturbations leave entry intact but shorten state duration by reducing self-transition probabilities. These findings demonstrate that state initiation and persistence are governed by distinct mechanisms, providing a framework for understanding how sensory and neuromodulatory signals jointly organize the temporal structure of behavior.

## Results

### Identification of latent behavioral states in complex foraging behavior

Nematodes provide a powerful comparative system for investigating how neural circuits organize behavior. Nematodes exhibit considerable diversity in their ecology and behavioral repertoires. The nematode *P. pacificus*, for example, combines microbial feeding with predation on other nematodes, extending beyond the exploration–exploitation framework described in *C. elegans* (Flavell et al. 2013; Wilecki et al. 2015). This raises the question of whether persistent behavioral states represent a general organizing principle that can also capture more complex behavioral repertoires. To address this question, we analyzed a high-resolution dataset of naturalistic, unrestrained foraging behavior in the predatory nematode *P. pacificus*. The dataset was obtained from clustering multi-dimensional behavioral variables such as speed, velocity, head swings, reversals and posture-related features and resulted in 6 distinct behavioral states (Eren et al., 2026, Fig. 1A-C). Thus, we asked whether these observed behaviors are organized into a smaller number of underlying latent states that capture the temporal structure of the behavioral repertoire.

**Figure 1:**
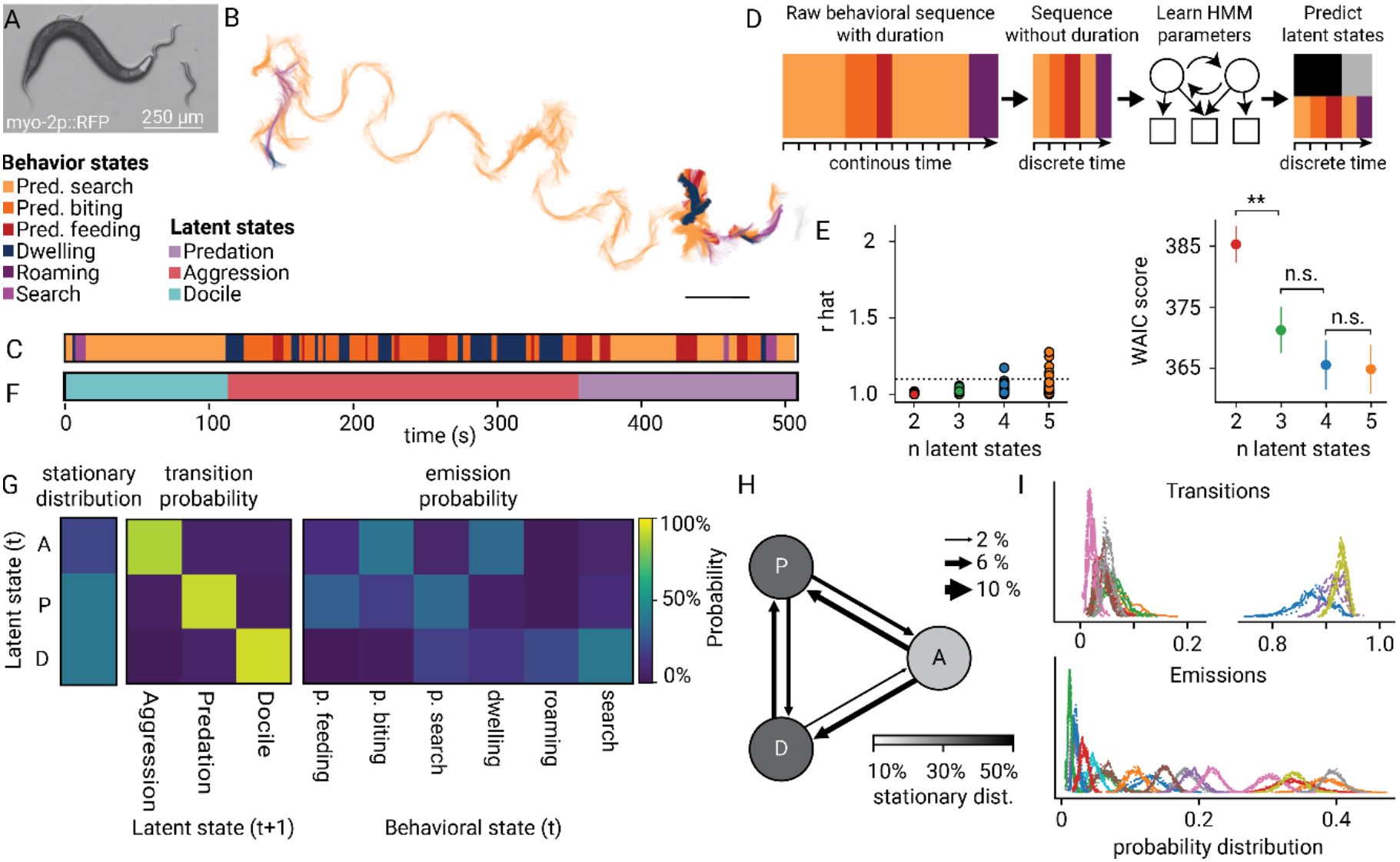
Latent state structure of predatory nematodes reveals three distinct latent states. **(A)** Representative image of an interaction between an adult *P. pacificus* predator expressing *myo-2p*::RFP in the pharynx and *C. elegans* larval prey. Scale bar 500 µm. Reproduced from Eren and Böger et al. (2026). **(B)** Representative trajectory of a single animal, colored by behavioral state (left). Scale bar 200 µm. **(C)** Ethogram of behavioral states over a representative 500 s recording: the six behavioral states are predatory search, predatory biting, predatory feeding, dwelling, roaming, and search. **(D)** Schematic of the HMM pipeline. Raw behavioral sequences with variable state duration are converted into duration-free sequences, used to fit hidden Markov model (HMM) parameters, and then used to predict the most likely latent state at each time point. **(E)** Model selection. Left, Gelman-Rubin convergence statistic (across HMMs fit with 2–5 latent states; values close to 1 indicate chain convergence. Right, WAIC scores across the same models. A three-state model significantly outperforms a two-state model (**), while four- and five-state models offer no further improvement (n.s.), supporting three latent states as the best-fitting model, see Sup. Table. 1 for Welch’s test result **(F)** Ethogram of the three inferred latent states over the same recording as in (C) are identified as predation, aggression, and docile. **(G)** Stationary distribution, transition probability, and emission probability matrices for the three-state model. Latent states: ‘Aggression’ (A), ‘Predation’ (P), ‘Docile’ (D). **(H)** Transition diagram of the three-state model. Circle shading indicates each state’s stationary distribution; arrow width indicates transition probability between states. **(I)** Posterior distributions of transition probabilities (top) and emission probabilities (bottom) obtained by sampling, corresponding to the matrices in (G).

To extract latent state dynamics from these behavioral recordings, we estimated a hidden Markov model (HMM) from the behavioral data using Bayesian inference (Fig. 1D).

To determine the number of latent states that best describe the data, we generated models with different number of latent states and compared model performance. We identified that three latent states best explain the observed behavioral dynamics while keeping model complexity low. Model comparison showed that a two-state mode of docile and aggressive states motivated by our previous observations based on long-term behavioral tracking was insufficient to fully capture the behavioral organization (Eren et al. 2026). This binary model fails to capture key features of the transition structure, including the frequent transitions between predatory biting and dwelling. The three-state model was robust across animals and datasets. This indicates that behavioral organization during foraging in *P. pacificus* cannot be reduced to a simple binary classification as observed in *C. elegans* (Fig. 1E, Sup. Table. 1, Sup. Fig. 1A,B).

Having established that three latent states are required to capture the behavioral dynamics, we next characterized their behavioral identities. By inferring the most likely latent state sequence from the observed behavioral data, we could identify which latent states correspond to which behavioral motifs. (Fig. 1F). These behavioral motifs arise from the emission probabilities that differ across the three latent states (Fig. 1G). The first latent state emits with high probability into ‘predatory biting’ and ‘dwelling’; the second emits primarily into ‘predatory feeding’ and ‘predatory search’, and to a lesser degree into ‘predatory biting’; the third emits mostly into non-predatory behaviors, along with ‘predatory search’. Based on these behavioral profiles, we termed the three latent states ‘Aggression’, ‘Predation’, and ‘Docile’. Predation is characterized by feeding and search, consistent with a nutritional drive, whereas Aggression combined frequent predatory biting with little predatory feeding, consistent with a bite-and-leave behavioral motif that likely kills the prey without exploiting it for nutrition.

The state duration and the complex behavioral repertoire of *P. pacificus* is organized into three temporally persistent modes with distinct behavioral identities and adaptive value.

We obtain stable parameter estimates for the wildtype data (Fig. 1I). This now enables us to compare the model across diverse perturbations of neuromodulator and sensory signaling, allowing us to determine how these impact latent state structure.

### Latent states depend on environmental context

As *P. pacificus* are facultative predators that can feed on bacterial diets as well as prey on other nematode larvae, including *C. elegans* (Wilecki et al. 2015), we next explored if the latent state dynamics change when animals are exposed to different food contexts. We refitted the transition matrix of the baseline model, keeping the emission probability fixed, to data of *P. pacificus* foraging on a patch of bacteria and both bacteria and *C. elegans* prey (Fig. 2A). As shown in Fig. 1G, animals preying on larvae showed a similar latent state occupancy for ‘Predation’ and ‘Docile’ (Fig. 2B). By predicting the most likely latent state sequence of the behavioral data, we observed that worms visited multiple states within one recording and that all three states were represented when animals were surrounded with only prey (Fig. 2C). In contrast, worms placed on bacterial food alone shifted state occupancy towards ‘Docile’, with a marked reduction in both ‘Predation’ and ‘Aggression’ (Fig. 2D-F, Sup. Fig. 2A). Strikingly, the addition of *C. elegans* larvae to the bacterial food source produced a robust change in latent state dynamics. ‘Predation’ remained similarly reduced compared with animals exposed to prey alone, whereas ‘Aggression’ was restored despite the availability of bacteria. However, the restored ‘Aggression’ state was less stable, resulting in shorter bouts and increased transitions between ‘Aggression’ and ‘Docile’, both in absolute and relative frequency (Fig. 2G–I, Sup. Fig. 2A). Thus, prey presence can engage aggressive behavioral dynamics even when an alternative nutritional resource is available.

**Figure 2:**
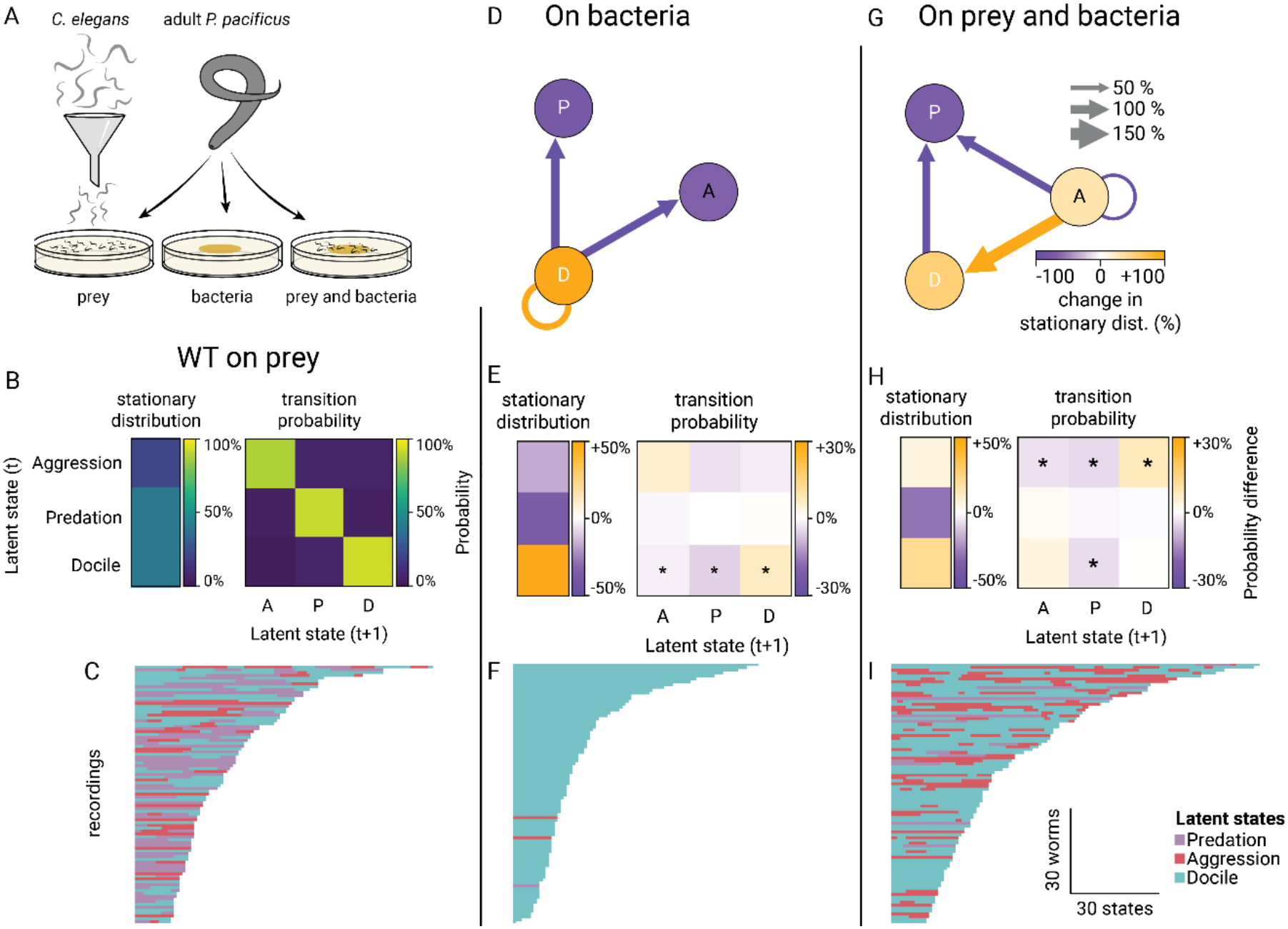
Food context shifts latent state occupancy and transition dynamics in *P. pacificu*s. **(A)** Schematic of the three feeding conditions used in this figure. Adult *P. pacificus* are placed on *C. elegans* larvae (“prey”), on bacterial food (“bacteria”), or both (“prey and bacteria”). **(B)** Stationary distribution (left) and transition probability matrix (right) for the three latent states (‘Aggression’, ‘Predation’, ‘Docile’) on larvae. This condition from Fig. 1A serves as the reference for the comparisons in (E) and (H). **(C)** Ethogram of latent states across individual recordings for wildtype animals on larvae alone, sorted by recording length. Latent states: Predation (lilac), Aggression (red), Docile (teal). **(D)** State diagram for wildtype animals on bacteria alone. Node color indicates the percent change in stationary distribution relative to the larvae-only condition in (B); arrow width indicates the percent change in transition probability between states (see legend in G), only arrows are shown that are practically non-equivalent to zero according to ROPE. **(E)** Difference in stationary distribution (left) and transition probability (right) for wildtype animals on bacteria alone, relative to larvae alone (B), * indicate practically non-equivalent to zero according to ROPE, see Sup. Table. 2 for ROPE results. **(F)** Ethogram of latent states across individual recordings for wildtype animals on bacteria alone, sorted by recording length. **(G)** State diagram for wildtype animals on bacteria and larvae combined, using the same style conventions as (D). **(H)** Difference in stationary distribution (left) and transition probability (right) for wildtype animals on bacteria and larvae combined, relative to larvae alone (B). **(I)** Ethogram of latent states across individual recordings for wildtype animals on bacteria and larvae combined, sorted by recording length.

### Neuromodulatory networks selectively bias latent states

As environmental context selectively alters latent state dynamics, we next asked whether neuromodulatory systems shape these behavioral states. Neuromodulatory networks have repeatedly been described to control behaviors across multiple timescales. This includes individual movements across short timescales as well as the regulation of persistent behavioral modes. Previous work in *P. pacificus* has established roles for the four major biogenic monoamines, serotonin, dopamine, tyramine, and octopamine, in predatory behavior, based on mutants defective in their biosynthesis (*Ppa-tph-1*, *Ppa-cat-2*, *Ppa-tdc-1*, and *Ppa-tbh-1*, respectively; Fig. 3A). Here, we ask how these same neuromodulators shape latent state dynamics rather than individual ‘atomic’ behaviors. We refitted the baseline model to data from these mutants on *C. elegans* larvae, keeping emission probabilities fixed as before to preserve latent state identity across datasets. This latent-state framework allowed us to uncover higher-order behavioral changes, and resolve how each monoamine reshapes the underlying structure of predatory behavior.

**Figure 3:**
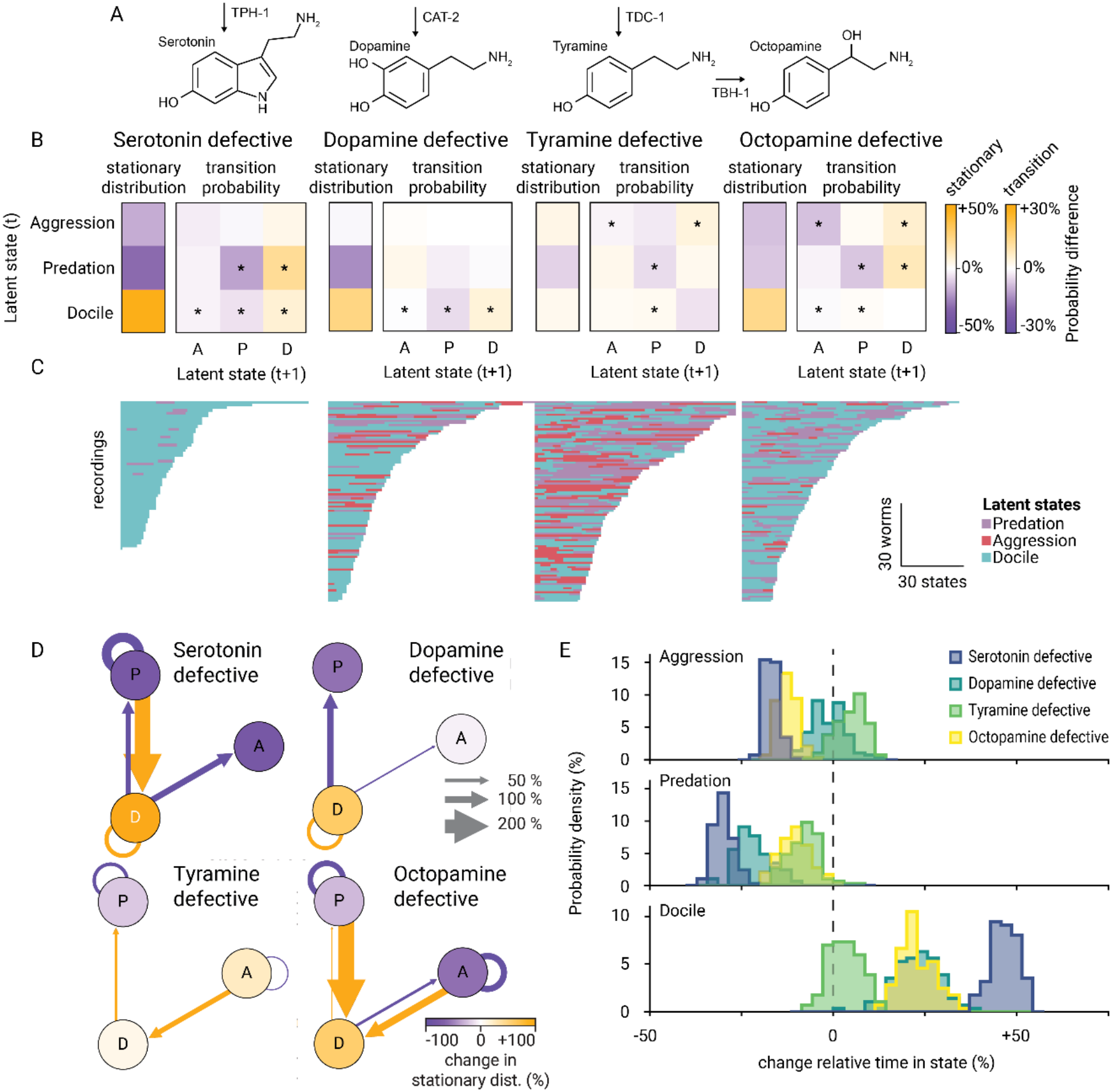
Monoamine-defective mutants show distinct latent state signatures. **(A)** Enzymes required for the biosynthesis of the four major monoamines. Knockouts of these enzymes generate animals lacking these bioamines. **(B)** Difference in stationary distribution (left) and transition probability (right) for serotonin-, dopamine-, tyramine-, and octopamine-defective mutants, relative to wildtype on *C. elegans* larvae. Latent states: ‘Aggression’ (A), ‘Predation’ (P), ‘Docile’ (D). Color scales as in Fig. 2, * indicate practically non-equivalent to zero according to ROPE, see Sup. Table. 2 for ROPE results. **(C)** Ethograms of latent states across individual recordings for each mutant, sorted by recording length. Latent states: Predation (lilac), Aggression (red), Docile (teal). **(D)** State diagrams for each mutant. Node color indicates the percent change in stationary distribution relative to wildtype; arrow color indicates the percent change in transition probability; arrow width indicates the magnitude of this change, only arrows are shown that are practically non-equivalent to zero according to ROPE. **(E)** Histogram of relative time in each state from sampled data (N=100, t=1000) relative to wildtype on *C. elegans* larvae for serotonin-, dopamine-, tyramine-, and octopamine-defective mutants.

The different monoamine mutants produced distinct effects on the latent state dynamics. Serotonin mutants have the most profound effect, markedly decreasing the stability of ‘Predation’ and ‘Aggression’ and biasing the transition to ‘Docile’. Serotonin has previously been shown to directly coordinate the teeth movement with pharyngeal pumping (Okumura et al. 2017; Ishita et al. 2021), a coupling that is essential for effective predation. In *C. elegans*, serotonin plays a similarly central role in feeding, promoting pharyngeal pumping (Sawin et al. 2000; Srinivasan et al. 2008; Song et al. 2012; Lee et al. 2017; Huang et al. 2023), and it also governs longer-timescale behavioral states, promoting dwelling over roaming during foraging (Flavell et al. 2013). Our results extend this dual role to *P. pacificus,* where serotonin appears to act at multiple levels of behavioral control, influencing both the activity of predatory tooth movements, and more broadly the animal’s persistence of predatory and aggressive states (Fig. 3A,B, Sup. Fig. 2B).

Dopamine-deficient mutants exhibited a more selective behavioral phenotype with a reduction in ‘Predation’, while ‘Aggression’ remains largely unaffected. Our ROPE analysis suggests this reflects altered transitions involving the ‘Docile’ state. In *C. elegans* dopamine promotes feeding in the presence of food and has been implicated in regulating aspects of locomotion behavior (Sawin et al. 2000; Oranth et al. 2018). Our results suggest a similar function for dopamine in *P. pacificus* with an additional contribution to predatory behaviors. More specifically, dopamine appears to promote engagement in the feeding-associated latent state, without affecting the aggressive state.

Changes in latent state dynamics were not always reflected in overall occupancy. Tyramine-defective mutants, by contrast, showed the smallest changes in stationary distribution, with a modest increase in both ‘Aggression’ and ‘Docile’. Despite this similarity in overall occupancy, state stability was reduced across the latent repertoire, indicating more frequent transitions between states. This extends our previous study (Eren et al. 2026), in which tyramine mutants showed no significant difference from wildtype animals when behavioral expression was assessed in terms of the overall usage, rather than its temporal organization. Here, our latent-state analysis reveals that this apparent similarity masked distinct underlying dynamics as tyramine mutants reach comparable state occupancy through less stable transitions, a distinction invisible to analyses based on individual behaviors alone. Thus, tyramine appears to regulate how long animals persist in behavioral states and how readily they transition between them, rather than simply determining which behaviors are expressed.

Finally, octopamine-defective mutants revealed that neuromodulatory control can extend across distinct latent states that share a broader behavioral function. These mutants had a marked increase in ‘Docile’ occupancy but this was not accompanied by changes in the transition probabilities from ‘Docile’. Instead, this seems to result through the altered latent state dynamics of both ‘Predation’ and ‘Aggression’ (Fig 3 B, C, Sup. Fig. 2B). We previously showed that octopamine promotes predatory behaviors in *P. pacificus* (Eren et al. 2026). Here, we extend this understanding by showing that both ‘Aggression’ and ‘Predation’ are promoted by octopamine to a similar degree. As both these states belong to the predatory repertoire of *P. pacificus*, octopamine may act at a higher level of behavioral organization to promote engagement with prey rather than feeding specifically. Together, these results show that neuromodulators do not simply regulate the expression of individual behaviors, but selectively shape the dynamics of latent behavioral states. Different neuromodulators influence distinct aspects of these dynamics, including state identity, persistence, and transitions, revealing a higher-order organization of neuromodulatory control over behavior.

### Interaction of sensory cues and internal state

While neuromodulators shape the dynamics of latent behavioral states, these states must remain responsive to incoming sensory information. Predation requires both mechanosensory and chemosensory cues which are integrated at the IL2 neurons placed around the mouth of the animal (Moreno et al. 2019; Roca et al. 2026). Interestingly, these sensory IL2 neurons are also gated by octopamine providing a potential point of interaction between sensory input and internal state. This interaction is mediated, at least in part, by the octopamine receptors SER-3 and SER-6, with SER-3 expressed in the head sensory IL2 neurons (Fig. 4 A) (Eren et al. 2026). To investigate the effect of sensory modalities on internal states, we refit the baseline model to data of *P. pacificus* with the IL2 neurons inhibited (Fig. 4B). The resulting changes in state occupancy resembled those of the octopamine-deficient animals including reduced ‘Aggression’ and ‘Predation’ and an increase in ‘Docile’ states. However, the underlying effects differed. In IL2 inhibited animals, the decrease in ‘Predation’ and ‘Aggression’ resulted from fewer transitions into these states, whereas in octopamine-deficient mutants it was associated with reduced state stability. Importantly, this suggests that sensory information from IL2 neurons facilitates the transition into and octopamine aids the maintenance of predatory and aggressive latent states. Furthermore, analysis of the octopamine receptor mutants *ser-3* and *ser-6* reveals similar latent dynamics compared to IL2 inhibited worms, suggesting that these receptors can also potentiate the probability of entering ‘Aggression’ or ‘Predation’ (Sup. Fig. 4A-C).

**Figure 4:**
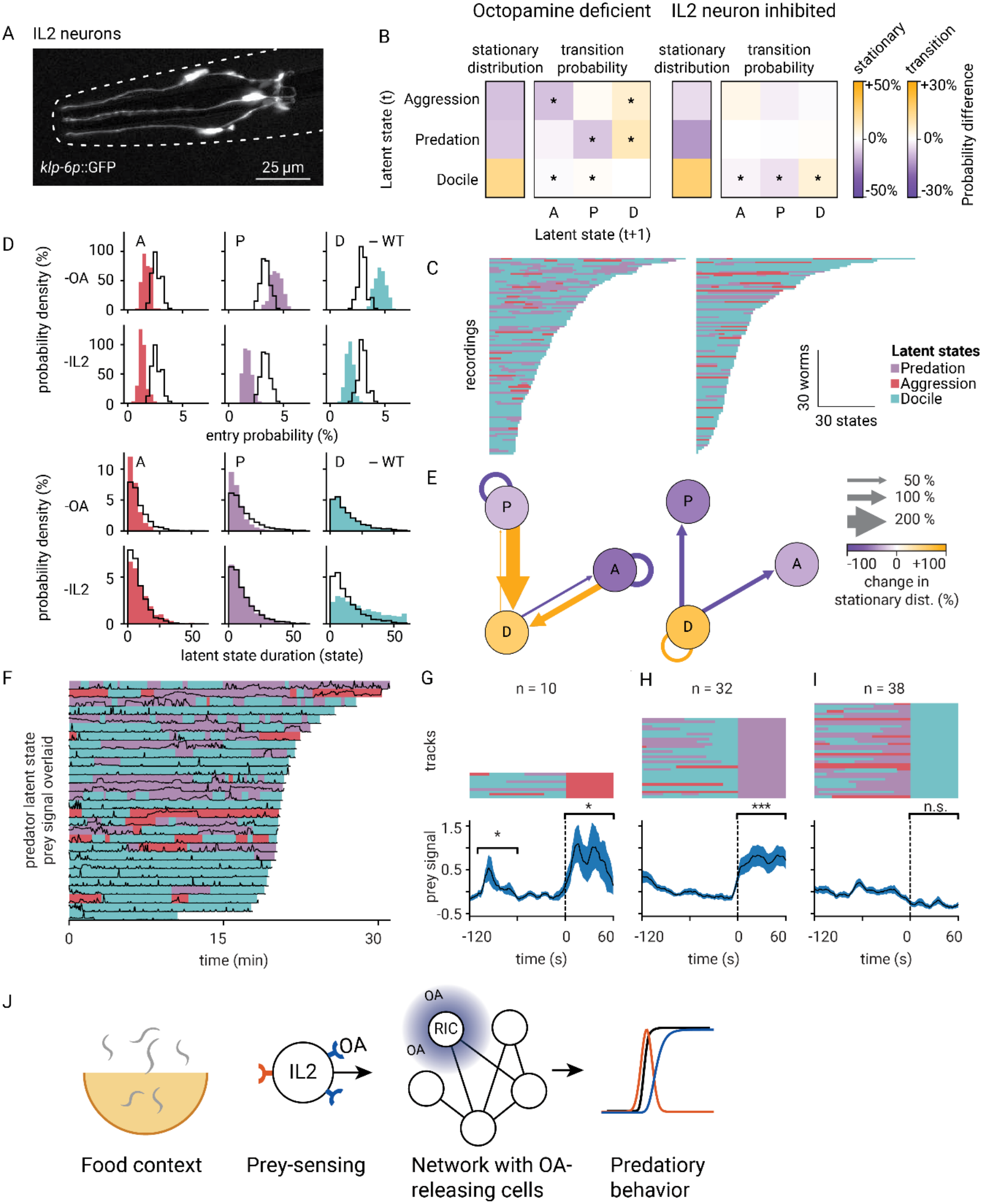
Sensory input and neuromodulators increase “Aggression” in a distinct manner. **(A)** *klp-6p*::GFP expressed in the IL2 neurons of *P. pacificus* hermaphrodite, dashed line shows worm outline. **(B)** Stationary distributions and transition probabilities for latent states (‘Aggression’, ‘Predation’, ‘Docile’) compared to wildtype for animals lacking octopamine (*tbh-1*) or with IL2 prey-sensing neurons inhibited on *C. elegans* larvae, * indicate practically non-equivalent to zero according to ROPE, see Sup. Table. 2 for ROPE results. **(C)** Ethograms of latent state sequences per recording for both conditions, sorted by recording length. **(D)** Latent state entry probability and duration for Aggression (red), Predation (lilac), and Docile (blue) states comparing octopamine-defective (-OA) and IL2-neuron-inhibited (-IL2) with wildtype (WT, black) animals. **(E)** State transition graphs for octopamine and IL2 neuron conditions; Node color indicates the percent change in stationary distribution relative to wildtype; arrow color indicates the percent change in transition probability; arrow width indicates the magnitude of this change, only arrows are shown that are practically non-equivalent to zero according to ROPE. **(F)** Stacked ethogram of n=28 predators, showing the predicted most likely latent state sequence over time, with corresponding prey signal. Prey signal quantifies GFP fluorescence from *C. elegans* prey expressed in the body wall muscles detected in front of the predator’s mouth opening. Signal increases indicate prey contact. **(G)** Ethogram and prey signal of n=10 tracks, aligned to ‘Aggression’ onset. Prey signal is shown as mean (black) ± s.e.m. (blue). **(H)** Ethogram and prey signal of n=31 tracks aligned to ‘Predation’ onset. Individual prey signal is shown in gray, prey signal is shown as mean (black) ± s.e.m. (blue). **(I)** Ethogram and prey signal of n=36 tracks aligned to ‘Docile’ onset; prey signal is shown as mean (black) ± s.e.m. (blue). Aligned prey signals were compared to zero using a one sample t-test. (*P < 0.05, ***P < 0.001, n.s.: not significant), see Sup. Table. 3 for t-test results. **(J)** Schematic of a neuronal pathway from octopamine producing neurons RIC to the head sensory neurons IL2 and over the RIP-I1 gap junction into the pharyngeal nervous system controlling feeding.

To further understand the influence of prey signal on latent state dynamics, we used an epifluorescence tracking microscope and recorded interactions between *P. pacificus* predators expressing a fluorescent reporter in the pharynx with *C. elegans* larvae expressing a fluorescent reporter in the body wall muscles (Ramahefarivo et al. 2026). This approach allows the simultaneous investigation of the predatory behavior with information about prey contact. The analysis revealed that long lasting prey contact was selectively shown during ‘Predation’ and ‘Aggression’, and decreased when worms transitioned to the ‘Docile’ state. Moreover, we observed an increased prey contact about 90 sec prior to ‘Aggression’ onset, suggesting that ‘Aggression’ could be induced by previous encounters with prey.

## Discussion

*C. elegans* foraging is commonly described in terms of two behavioral states, roaming and dwelling (Flavell et al. 2013). However, *P. pacificus* exhibits a more complex repertoire that combines bacterial feeding with predation on other nematodes and aggressive interactions over shared food resources. Using hidden Markov models, we find that foraging in *P. pacificus* is instead organized by three latent states including distinct ‘Aggression’ and ‘Predation’ states. Both states include biting behavior, but they differ in their temporal organization and ecological function. While ‘Predation’ is associated with food intake, ‘Aggression’ appears to reflect interactions aimed at removing competitors rather than obtaining nutrients. This distinction is consistent with the multiple ecological roles of predatory behavior in *P. pacificus*, which can involve both nutrient acquisition and competition over food resources (Quach et al. 2022; Eren et al. 2026). Our findings therefore suggest that similar behavioral actions can form part of distinct states serving different ecological functions.

Beyond their distinct ecological functions, the expression of behavioral states is strongly influenced by environmental conditions. For example, in *C. elegans* food context biases the animals either to exploit or to explore (Ji et al. 2021) and in flies, CO_2_ only is attractive when flies are in an active state associated with foraging (van Breugel et al. 2018). In *P. pacificus,* the same three latent states were present across prey, bacterial and mixed-food environments, but their occupancy, duration and transition probabilities differed across contexts. These findings suggest that sensory information about prey and alternative food sources does not create an entirely new behavioral repertoire, but instead shapes how animals enter, maintain and exit existing latent states. This enables *P. pacificus* to adjust its behavioral output according to food availability and the presence of competitors.

A key question is how environmental information and internal needs are translated into changes in latent-state dynamics. Neuromodulatory signaling is well positioned to mediate this process, as neuromodulators can regulate the entry into, persistence of and transition between behavioral states. For example, tyramine can encode a fly’s nutritional state, driving the initiation of foraging over mating (Cheriyamkunnel et al. 2021) and the exploration-exploitation states in zebrafish larvae are associated with state-dependent neuromodulatory retuning of sensorimotor dynamics correlated with state duration (Marques et al. 2020). Furthermore. neuromodulators can exert opposing effects on behavior (Flavell et al. 2013) or converge to regulate shared behavioral outputs (Li et al. 2018). In *P. pacificus*, our findings suggest that multiple monoamines regulate distinct, sometimes overlapping, components of latent-state dynamics. Dopamine had relatively selective effects, whereas perturbations of tyramine and octopamine signaling produced broader changes in state occupancy and transitions. Together, these findings support a model in which latent-state dynamics emerge from the combinatorial action of multiple neuromodulatory pathways, rather than by a single global modulatory signal.

Neuromodulatory effects operate alongside sensory inputs that provide information about the external environment. In *C. elegans*, sensory input biases behavioral state changes that are governed by neuromodulators (Flavell et al. 2013; Ji et al. 2021). In *P. pacificus* the IL2 neurons are important for prey detection and octopamine acts on these neurons via the receptor SER-3 (Roca et al. 2026; Eren et al. 2026). Importantly, inhibiting IL2 neurons and perturbing octopamine signaling produced distinct changes in latent-state occupancies and transition probabilities. This dissociation suggests that octopamine does not merely regulate the probability of prey detection by the IL2 neurons, but instead, octopaminergic signaling may regulate the dynamics of a broader circuit that includes these sensory inputs. Therefore, this would influence how behavioral states persist and transition although the identity of the other neurons involved remains to be determined.

A possible framework for understanding the interaction between sensory cues and neuromodulation is through changes in neural population dynamics. Sensory inputs can shift network activity towards context-appropriate trajectories, whereas neuromodulatory signals may stabilize, prolong or reshape those trajectories. Consistent with this possibility, recurrent-network models show that inputs can reconfigure dynamical flow fields, while neuromodulatory gating can stabilize transient dynamics and alter the structure of population manifolds (Ramesan et al. 2026; Goto et al. 2026). This provides a potential mechanism for understanding how sensory information and neuromodulation jointly shape behavioral state dynamics, although whether these principles also apply to the IL2-associated circuit in *P. pacificus* remains to be uncovered.

Similar behavioral actions can be organized into distinct latent states with different temporal structure and ecological function. In *P. pacificus,* both ‘Predation’ and ‘Aggression’ involve biting, but only ‘Predation’ couples biting with feeding. Latent states therefore determine not only which actions are performed, but also how these are combined into appropriate sequences. The reuse of ‘atomic’ components is also evident in other systems, including the reuse of motor primitives to form complex motion (Giszter 2015) and the reuse of behavioral syllables across context-dependent states (Weinreb et al. 2026). Moreover, this flexibility may provide a substrate for behavioral evolution. Neuromodulators have been implicated in the evolution of behavioral diversity and could enable existing behavioral components to be deployed in new combinations, without requiring entirely new actions or extensive circuit rewiring. (Katz et al. 2014; Roberts et al. 2022). Thus, neuromodulatory regulation of behavioral-state dynamics may provide an important mechanism through which behavioral repertoires are diversified during evolution, facilitating the emergence of novel behavioral adaptations.

## Methods

### Dataset

To investigate latent-state dynamics during *Pristionchus pacificus* foraging, we reanalyzed behavioral datasets from Eren and Böger et al. (2026), available through the Open Science Framework (OSF; accession cua87). Details of strains, culture conditions, and data acquisition are reported in the original study. Briefly, young adult hermaphrodite *P*. *pacificus* were recorded using PharaGlow (Bonnard et al. 2022), and behavior was classified using the machine-learning framework described in Eren and Böger et al. (2026).

The datasets included wild-type animals recorded on *C. elegans* larvae, OP50 bacteria, or both food sources, as well as adult monoamine-mutant animals and *klp-6p*::HisCl animals exposed to 10 mM histamine while foraging on *C. elegans* larvae. Unless stated otherwise, N2 *C. elegans* larvae were used as prey. The datasets included in each analysis are listed in Table 1.

**Table 1:** Strain collection and data used from Eren and Böger et al. (2026)

| Strain | Genomics | Data source | Data ID |
|---|---|---|---|
| JWL27 | bnnIs1 [*Ppa-myo-2p*::TurboRFP] | osf.io/cua87 | Exp1_WT_larvae, Exp1_WT_OP50, Exp1_WT_mixed |
| JWL50 | *tph-1(tu628); bnnIs1* [*Ppa-myo-2p*::TurboRFP] | osf.io/cua87 | Exp2_tph1_larvae |
| JWL121 | *cat-2(tu1023); bnnIs1* [*Ppa-myo-2p*::TurboRFP] | osf.io/cua87 | Exp2_cat2_larvae |
| JWL112 | *tbh-1(cbh32); bnnIs1* [*Ppa-myo-2p*::TurboRFP] | osf.io/cua87 | Exp2_tbh1_larvae |
| JWL122 | *tdc-1(tu1007); bnnIs1* [*Ppa-myo-2p*::TurboRFP] | osf.io/cua87 | Exp2_tdc1_larvae |
| JWL257 | bnnEx22 [*Ppa-klp-6*::HisCl ; Ppa-mec-6::GFP];<br>bnnIs1 [*Ppa-myo-2p*:: TurboRFP] | osf.io/cua87 | Exp4_klp6HisCl_his10 |

The previously classified behavioral labels comprised predatory biting, predatory feeding, dwelling, roaming, search, and predatory search. Before fitting latent-state models, we converted each recording into a sequence of behavioral-bout identities, such that each bout contributed one observation regardless of its duration. Bout duration was omitted because it differed only modestly among behavioral labels and was not included as a model feature.

### Model

To investigate the underlying latent dynamics of the behavioral states in wildtype worms, we first fit data of WT worms on prey to a custom hidden Markov model (Rabiner 1989) using the forward-backward algorithm, implemented in numpyro (Phan et al. 2019). The forward backward algorithm is an inference method that computes the probability of each hidden state at each time step given a sequence of observations and model parameters in form of a transition and emission matrix. First, the initial forward probability and the forward recursion is calculated as:

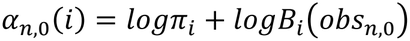

For *t* ≥ 1

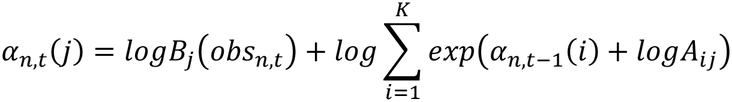

If *duration(obs_n_)* < t ≤ T

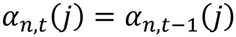

with *T* being the maximum sequence length, *N* being the number of recordings, *obs* being the observed behavioral sequences, *B* the emission matrix, *A* the transition matrix, *π* the equilibrium distribution of the transition matrix and *K* being the number of latent states. Next, the initial backward probability and backward recursion is calculated as:

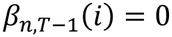

For *t* = *T* − 2,…,0

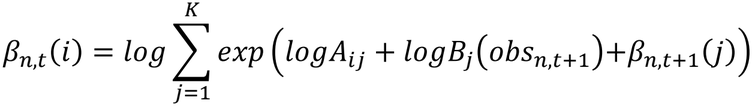

If *duration(obs_n_)* < *t* ≤ T

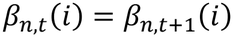

Finally, the probability of the observation sequence was calculated as:

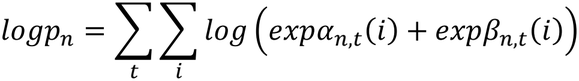

The parameter estimation was done using Markov chain Monte Carlo (MCMC), specifically the Metropolis-Adjusted Langevin Algorithm (Roberts et al. 1996) with a tempering kernel implemented in tensorflow (TensorFlow Developers 2026), using 4 chains and 10 replicas, with inverse temperatures as 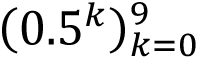 and the probability for swaps being 0.1, with 50000 warm-up samples and 10000 samples.

We fit multiple models with different number of latent states, 2 to 5, to find the best number of latent states to explain the data. To measure model convergence, we computed how well the model agreed across chains using the Gelman-Rubin statistic (*r̂*-score) (Gelman et al. 1992). To assess model performance, we also compared the probabilities of the different models using the widely-applicable-information-criterium (WAIC) (Watanabe 2010) and computed pairwise significance with Welch’s test. To obtain HMM parameters for transition probability and emission probability for the baseline HMM model, we calculated the mean parameters of the best performing model.

### Model Analysis

To estimate changes in latent state dynamics in mutant and WT animals in different food contexts, we refit the transition parameter of the baseline HMM model to the new datasets. During this, the emission matrix was fixed, in order to enable the comparison between the different experiments and to recover latent state dynamics for the same latent states across experiments. The same inference approach was used as for the baseline model.

To assess parameter differences between refitted models and the baseline model, we first calculate distribution *d* as the parameter distribution centered by the mean of the baseline model. Following, we use the Region of Practical Equivalence (ROPE) analysis (Kruschke 2018), with ROPE to range from [−0.1 ∗ *SD_d_*, 0.1 ∗ *SD_d_*], to test for equivalence. If the 95 % Credible Interval falls completely outside ROPE, we consider the parameter to be practically non-equivalent to the baseline model.

For visualization we plotted the transitions as network plots. For the baseline model we show the unprocessed transition probabilities, for the other models we show the transition probabilities normalized by the baseline transition probabilities.

Furthermore, to compare the latent state composition in the recordings, we predicted the most likely latent state sequence for all datasets using the Viterbi algorithm.

### Environmental and behavioral tracking

To investigate the influence of environmental information on latent state changes, we tracked individual *P. pacificus* young adult hermaphrodites (predator) expressing a red fluorescent reporter in the pharynx (JWL27: *Ppa-myo-2p*::RFP) and simultaneously recorded *C. elegans* larvae (prey) expressing a green fluorescent reporter in the body wall muscles (strain SJ4103: *zcls14*[*myo-3p*::GFP]), using an epifluorescence dual-color tracking microscope. Freshly starved plates of SJ4103 prey were washed with M9, filtered with a 20-μm nylon filter two times and centrifuged at 300 rpm to extract a pure larval culture. Then, 3 μl of the pellet and predators were transferred onto a 10-cm NGM imaging plate. The larvae were allowed to disperse for at least 2 h before recording. The microscope featured a 16-mm objective and a 50-mm tube lens. The camera used was a Basler acA3088-57um with 2×2 binning. To compensate for the different brightness of the fluorophores, the red channel was attenuated by a neutral density filter with an optical density of 0.6. Prey signals were extracted from the GFP channel with a 55-μm-wide circular mask, centered at the anterior end of the predator using the extracted centerline of the pharynx as a guide. Prey signals was calculated as:

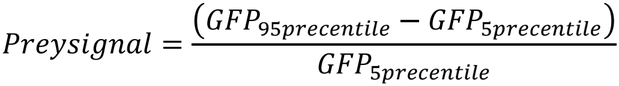

Here, we used the Viterbi algorithm to predict the most likely latent state sequence from the behavioral states, and analyzed changes in the prey signal in regard to latent state changes. Tracks were aligned to the onset of latent states, and the prey signal was normalized to the baseline, defined as the mean between 120 s before onset to onset:

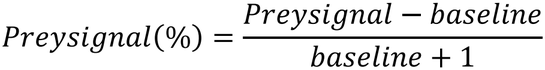

Aligned prey signals were tested for significance to zero using a one-sample t-test. The mean for prey signal was calculated for a window from latent state onset at 0 s to +60 s, and compared with a one-sample upper-tailed t-test. The test was conducted across 10 (Aggression), 32 (Predation) and 38 (Docile) paired observations, with statistical significance defined as \**p* < 0.05, ***p < 0.001.

## Acknowledgments

We would like to thank Greg Stephens, Daiki Goto, Hector Manuel Lopez Rios and Suriyanarayanan Vaikuntanathan for useful discussions, Fumie Hiramatsu for help imaging with confocal imaging strains (MPI for Biology, Tübingen) and Satoshi Suo for *C. elegans* strain VN443. The *C. elegans* strain SJ4103 was provided by the CGC, which is funded by NIH Office of Research Infrastructure Programs (P40 OD010440).

## Funding

This work was funded by the Max Planck Society, by the German Research Foundation (DFG)-project number 537609931 and by the iBehave Network (sponsored by the Ministry of Culture and Science of the State of North Rhine-Westphalia).

## Author contributions

Conceptualization: LB, MS, JWL

Methodology: LB, MS

Investigation: LB

Visualization: LB

Funding acquisition: MS, JWL

Project administration: MS, JWL

Supervision: MS, JWL

Writing – original draft: LB, MS, JWL Writing – review & editing: LB, MS, JWL

## Competing interests

The authors declare no competing interests.

## Materials and Correspondence

All correspondence and material requests should be addressed to.

## Data availability

All data are available in the main text or the supplementary, and behavioral tracking data are on OSF at https://osf.io/cua87 and latent state data on Keeper at https://keeper.mpdl.mpg.de/d/130f1bd3116b4a12a417. Raw data from behavioral tracking will be made available via file transfer upon reasonable request, as these data are > 200 GB.

## Code availability

The code underlying the data analysis presented in this manuscript can be accessed under a GPL 3.0 license at https://github.com/scholz-lab/Predation_HMM the code used for the behavioral prediction can be accessed at https://github.com/scholz-lab/PpaPred.

## Supplementary information

**Supplementary Table 1:**
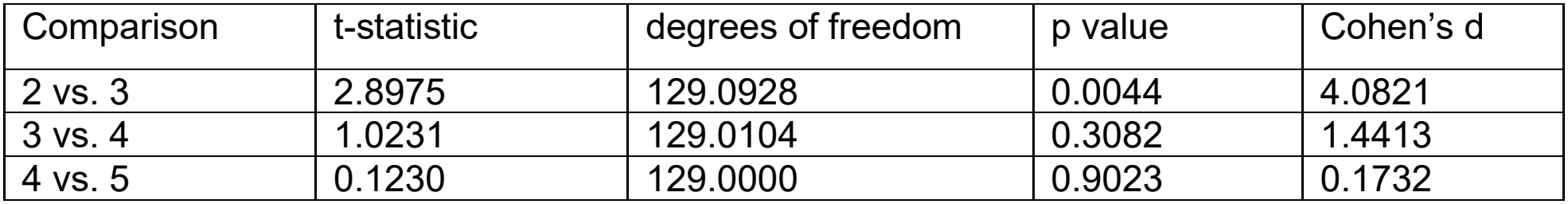
Welch’s t test on WAIC scores across the HMM models with 2 to 5 latent states. A three-state model significantly outperforms a two-state model, while four- and five-state models offer no further improvement.

**Supplementary Table 2:** ROPE statistic on difference in transition probability for all conditions shown in Fig. 2-4, wildtype animals on bacteria, on both bacteria and *C. elegans* larvae, neuromodulator mutants for dopamine (cat-2), octopamine (tbh-1), tyramine and octopamine (tdc-1) and serotonin (tph-1) on *C. elegans* larvae, for all transitions between the three latent states ‘Aggression’ (A), ‘Predation’ (P) and ‘Docile’ (D), transition direction is denoted by →. ROPE notes the Region of Practical Equivalence, ‘in ROPE’ notes the fraction of data points within the 95 % credible interval (95 % CI) that fall inside ROPE.

| Condition | transition | ROPE | in ROPE | 95 % CI |
|---|---|---|---|---|
| WT bacteria | A → A | -0.0031, 0.0031 | 0.0306 | -0.0497, 0.0681 |
| WT bacteria | A → P | -0.0016, 0.0016 | 0.0103 | -0.0447, 0.0175 |
| WT bacteria | A → D | -0.0025, 0.0025 | 0.0708 | -0.0302, 0.0637 |
| WT bacteria | P → A | -0.0021, 0.0021 | 0.0606 | -0.031, 0.0516 |
| WT bacteria | P → P | -0.0035, 0.0035 | 0.0717 | -0.0837, 0.0517 |
| WT bacteria | P → D | -0.0025, 0.0025 | 0.0793 | -0.0334, 0.0613 |
| WT bacteria | D → A | -0.0001, 0.0001 | 0 | -0.048, -0.0447 |
| WT bacteria | D → P | -0.0001, 0.0001 | 0 | -0.0411, -0.0385 |
| WT bacteria | D → D | -0.0001, 0.0001 | 0 | 0.0839, 0.0889 |
| WT mixed | A → A | -0.0023, 0.0023 | 0.0026 | -0.1063, -0.0143 |
| WT mixed | A → P | -0.0005, 0.0005 | 0 | -0.0467, -0.0259 |
| WT mixed | A → D | -0.0022, 0.0022 | 0 | 0.0549, 0.144 |
| WT mixed | P → A | -0.0024, 0.0024 | 0.0824 | -0.0213, 0.0731 |
| WT mixed | P → P | -0.0027, 0.0027 | 0.0813 | -0.0663, 0.0401 |
| WT mixed | P → D | -0.0015, 0.0015 | 0.0374 | -0.0404, 0.0167 |
| WT mixed | D → A | -0.0011, 0.0011 | 0.0546 | -0.0093, 0.034 |
| WT mixed | D → P | -0.0003, 0.0003 | 0 | -0.0366, -0.0242 |
| WT mixed | D → D | -0.0011, 0.0011 | 0.0132 | -0.0029, 0.0406 |
| *cat-2* larvae | A → A | -0.0024, 0.0024 | 0.0626 | -0.0736, 0.02 |
| *cat-2* larvae | A → P | -0.0019, 0.0019 | 0.0874 | -0.0243, 0.052 |
| *cat-2* larvae | A → D | -0.0015, 0.0015 | 0.0588 | -0.0118, 0.0467 |
| *cat-2* larvae | P → A | -0.0024, 0.0024 | 0.0471 | -0.0089, 0.0851 |
| *cat-2* larvae | P → P | -0.0025, 0.0025 | 0.0806 | -0.0688, 0.0266 |
| *cat-2* larvae | P → D | -0.0012, 0.0012 | 0.0313 | -0.0362, 0.0094 |
| *cat-2* larvae | D → A | -0.0005, 0.0005 | 0 | -0.0394, -0.0188 |
| *cat-2* larvae | D → P | -0.0003, 0.0003 | 0 | -0.037, -0.0237 |
| *cat-2* larvae | D → D | -0.0006, 0.0006 | 0 | 0.0491, 0.0725 |
| *tbh-1* larvae | A → A | -0.0034, 0.0034 | 0.0005 | -0.1689, -0.0351 |
| *tbh-1* larvae | A → P | -0.0028, 0.0028 | 0.0793 | -0.0191, 0.0854 |
| *tbh-1* larvae | A → D | -0.0033, 0.0033 | 0.0036 | 0.0162, 0.1431 |
| *tbh-1* larvae | P → A | -0.001, 0.001 | 0.0236 | -0.03, 0.0071 |
| *tbh-1* larvae | P → P | -0.0019, 0.0019 | 0 | -0.0967, -0.0245 |
| *tbh-1* larvae | P → D | -0.0017, 0.0017 | 0 | 0.0406, 0.1065 |
| *tbh-1* larvae | D → A | -0.0004, 0.0004 | 0 | -0.0413, -0.0255 |
| *tbh-1* larvae | D → P | -0.0008, 0.0008 | 0.0107 | 0.0012, 0.0342 |
| *tbh-1* larvae | D → D | -0.0009, 0.0009 | 0.0115 | -0.0006, 0.0336 |
| *tdc-1* larvae | A → A | -0.0019, 0.0019 | 0.0078 | -0.0794, -0.0044 |
| *tdc-1* larvae | A → P | -0.0011, 0.0011 | 0.0168 | -0.0352, 0.0077 |
| *tdc-1* larvae | A → D | -0.0017, 0.0017 | 0 | 0.0259, 0.092 |
| *tdc-1* larvae | P → A | -0.0015, 0.0015 | 0.0201 | -0.0031, 0.0561 |
| *tdc-1* larvae | P → P | -0.0016, 0.0016 | 0.0097 | -0.0651, -0.0028 |
| *tdc-1* larvae | P → D | -0.0012, 0.0012 | 0.0654 | -0.017, 0.0325 |
| *tdc-1* larvae | D → A | -0.0009, 0.0009 | 0.0223 | -0.03, 0.004 |
| *tdc-1* larvae | D → P | -0.001, 0.001 | 0.0013 | 0.0096, 0.0472 |
| *tdc-1* larvae | D → D | -0.001, 0.001 | 0.0369 | -0.034, 0.006 |
| *tph-1* larvae | A → A | -0.0059, 0.0059 | 0.0709 | -0.1943, 0.0304 |
| *tph-1* larvae | A → P | -0.0036, 0.0036 | 0.0972 | -0.0349, 0.1098 |
| *tph-1* larvae | A → D | -0.0053, 0.0053 | 0.094 | -0.0177, 0.1843 |
| *tph-1* larvae | P → A | -0.0016, 0.0016 | 0.0356 | -0.0322, 0.03 |
| *tph-1* larvae | P → P | -0.0043, 0.0043 | 0.0025 | -0.1966, -0.0284 |
| *tph-1* larvae | P → D | -0.0041, 0.0041 | 0 | 0.0361, 0.1985 |
| *tph-1* larvae | D → A | -0.0002, 0.0002 | 0 | -0.0468, -0.0395 |
| *tph-1* larvae | D → P | -0.0006, 0.0006 | 0.0003 | -0.0334, -0.011 |
| *tph-1* larvae | D → D | -0.0006, 0.0006 | 0 | 0.0537, 0.0785 |
| *kpl-6*::HisCl larvae +histamine | A → A | -0.0023, 0.0023 | 0.0817 | -0.0519, 0.0398 |
| *kpl-6*::HisCl larvae +histamine | A → P | -0.0017, 0.0017 | 0.0432 | -0.0374, 0.0291 |
| *kpl-6*::HisCl larvae +histamine | A → D | -0.0017, 0.0017 | 0.0735 | -0.0165, 0.0505 |
| *kpl-6*::HisCl larvae +histamine | P → A | -0.0013, 0.0013 | 0.0802 | -0.0216, 0.0308 |
| *kpl-6*::HisCl larvae +histamine | P → P | -0.0018, 0.0018 | 0.0747 | -0.0347, 0.0326 |
| *kpl-6*::HisCl larvae +histamine | P → D | -0.0012, 0.0012 | 0.0687 | -0.0261, 0.0223 |
| *kpl-6*::HisCl larvae +histamine | D → A | -0.0003, 0.0003 | 0 | -0.0451, -0.0329 |
| *kpl-6*::HisCl larvae +histamine | D → P | -0.0004, 0.0004 | 0 | -0.0317, -0.0159 |
| *kpl-6*::HisCl larvae +histamine | D → D | -0.0005, 0.0005 | 0 | 0.0538, 0.0738 |
| *lgc-55* larvae | A → A | -0.0023, 0.0023 | 0 | -0.137, -0.0462 |
| *lgc-55* larvae | A → P | -0.0015, 0.0015 | 0.059 | -0.0314, 0.0261 |
| *lgc-55* larvae | A → D | -0.0021, 0.0021 | 0 | 0.0567, 0.1406 |
| *lgc-55* larvae | P → A | -0.0015, 0.0015 | 0.0905 | -0.0184, 0.0408 |
| *lgc-55* larvae | P → P | -0.0021, 0.0021 | 0.0085 | -0.0852, -0.0041 |
| *lgc-55* larvae | P → D | -0.0017, 0.0017 | 0.0124 | 0.0011, 0.0678 |
| *lgc-55* larvae | D → A | -0.0008, 0.0008 | 0.0539 | -0.0213, 0.0095 |
| *lgc-55* larvae | D → P | -0.0006, 0.0006 | 0.0215 | -0.0216, 0.0029 |
| *lgc-55* larvae | D → D | -0.0008, 0.0008 | 0.0106 | -0.0004, 0.0319 |
| *ser-6 larvae* | A → A | -0.003, 0.003 | 0.0649 | -0.0946, 0.026 |
| *ser-6 larvae* | A → P | -0.0016, 0.0016 | 0.0352 | -0.0372, 0.0271 |
| *ser-6 larvae* | A → D | -0.0025, 0.0025 | 0.0218 | -0.001, 0.096 |
| *ser-6 larvae* | P → A | -0.0014, 0.0014 | 0.0444 | -0.0295, 0.0265 |
| *ser-6 larvae* | P → P | -0.0022, 0.0022 | 0.0497 | -0.0734, 0.0133 |
| *ser-6 larvae* | P → D | -0.002, 0.002 | 0.0232 | -0.0036, 0.0735 |
| *ser-6 larvae* | D → A | -0.0003, 0.0003 | 0 | -0.0436, -0.0313 |
| *ser-6 larvae* | D → P | -0.0003, 0.0003 | 0 | -0.0348, -0.0228 |
| *ser-6 larvae* | D → D | -0.0004, 0.0004 | 0 | 0.0588, 0.0751 |
| *ser-3 larvae* | A → A | -0.004, 0.004 | 0.0066 | -0.167, -0.0114 |
| *ser-3 larvae* | A → P | -0.0028, 0.0028 | 0.0943 | -0.029, 0.0763 |
| *ser-3 larvae* | A → D | -0.0035, 0.0035 | 0.0062 | 0.0117, 0.1494 |
| *ser-3 larvae* | P → A | -0.0008, 0.0008 | 0.0058 | -0.0336, -0.0026 |
| *ser-3 larvae* | P → P | -0.0012, 0.0012 | 0.0734 | -0.0232, 0.0252 |
| *ser-3 larvae* | P → D | -0.0011, 0.0011 | 0.0229 | -0.0032, 0.0397 |
| *ser-3 larvae* | D → A | -0.0003, 0.0003 | 0 | -0.0446, -0.0331 |
| *ser-3 larvae* | D → P | -0.0004, 0.0004 | 0.0009 | -0.0226, -0.0054 |
| *ser-3 larvae* | D → D | -0.0005, 0.0005 | 0 | 0.043, 0.0635 |

**Supplementary Table 3:** One sample t-test of aligned prey signal between 0 – 60 s to onset for Aggression, Predation and Docile and -110 - -60 s to onset for Aggression compared to 0.

| Latent state | Time range | t-statistic | p-value | Cohens d | N |
|---|---|---|---|---|---|
| Aggression | 0 – 60 s | 2.0151 | 0.0374 | 0.6717 | 10 |
| Predation | 0 – 60 s | 3.8609 | 0.0003 | 0.6934 | 32 |
| Docile | 0 – 60 s | -6.3406 | 1.0 | -1.0424 | 38 |
| Aggression | -110 – -60 s | 1.9848 | 0.0392 | 0.6616 | 10 |

---

**Supplementary Figure 1:**
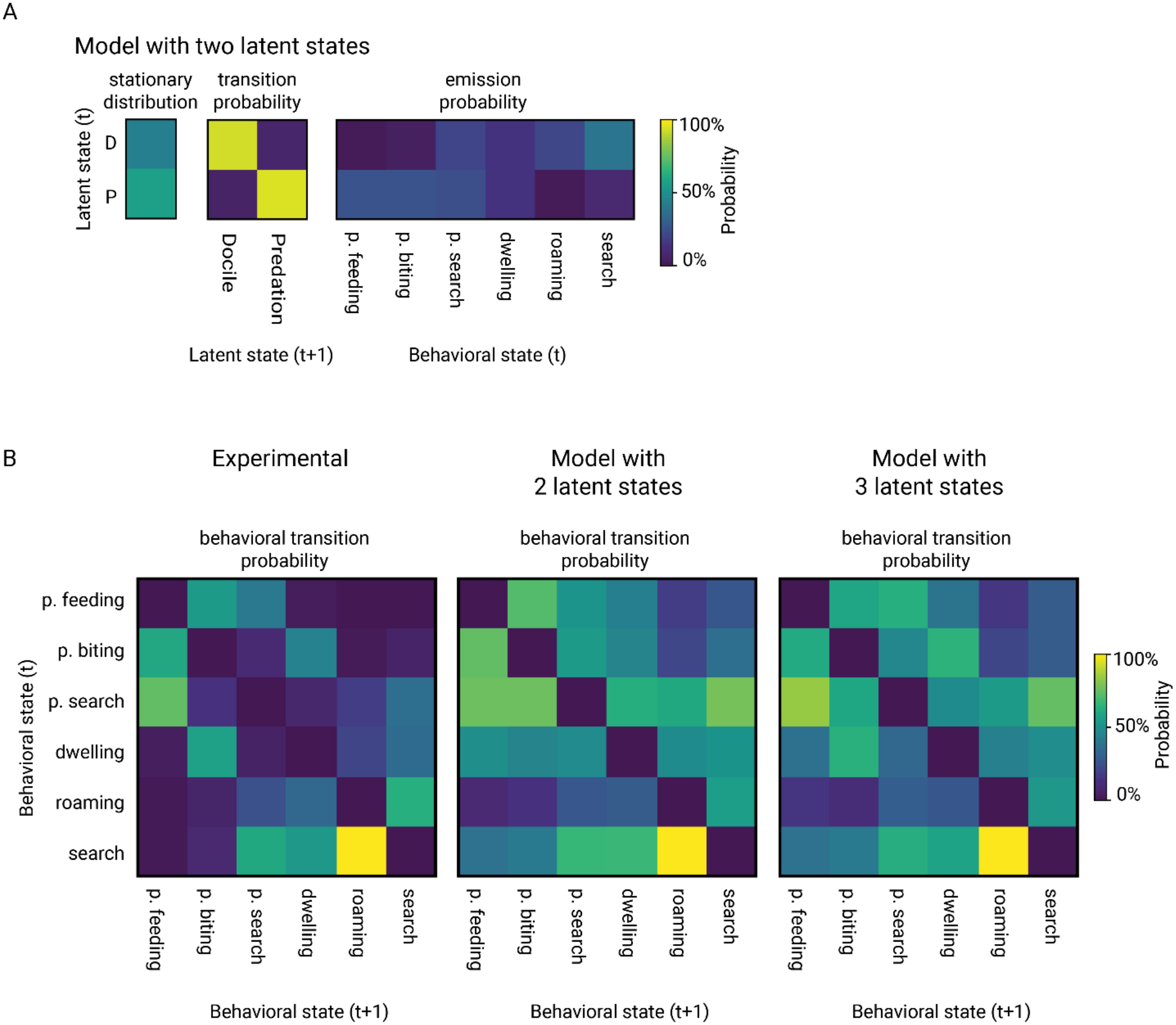
**(A)** Stationary distribution, transition probability, and emission probability matrices for the two-state model. Latent states: ‘Predation’ (P), ‘Docile’ (D). **(B)** Behavioral transition probabilities from experimental data for WT on *C. elegans* larvae, for sampled data from the two-state model and the 3-state model, fitted to WT on *C. elegans* larvae.

**Supplementary Figure 2:**
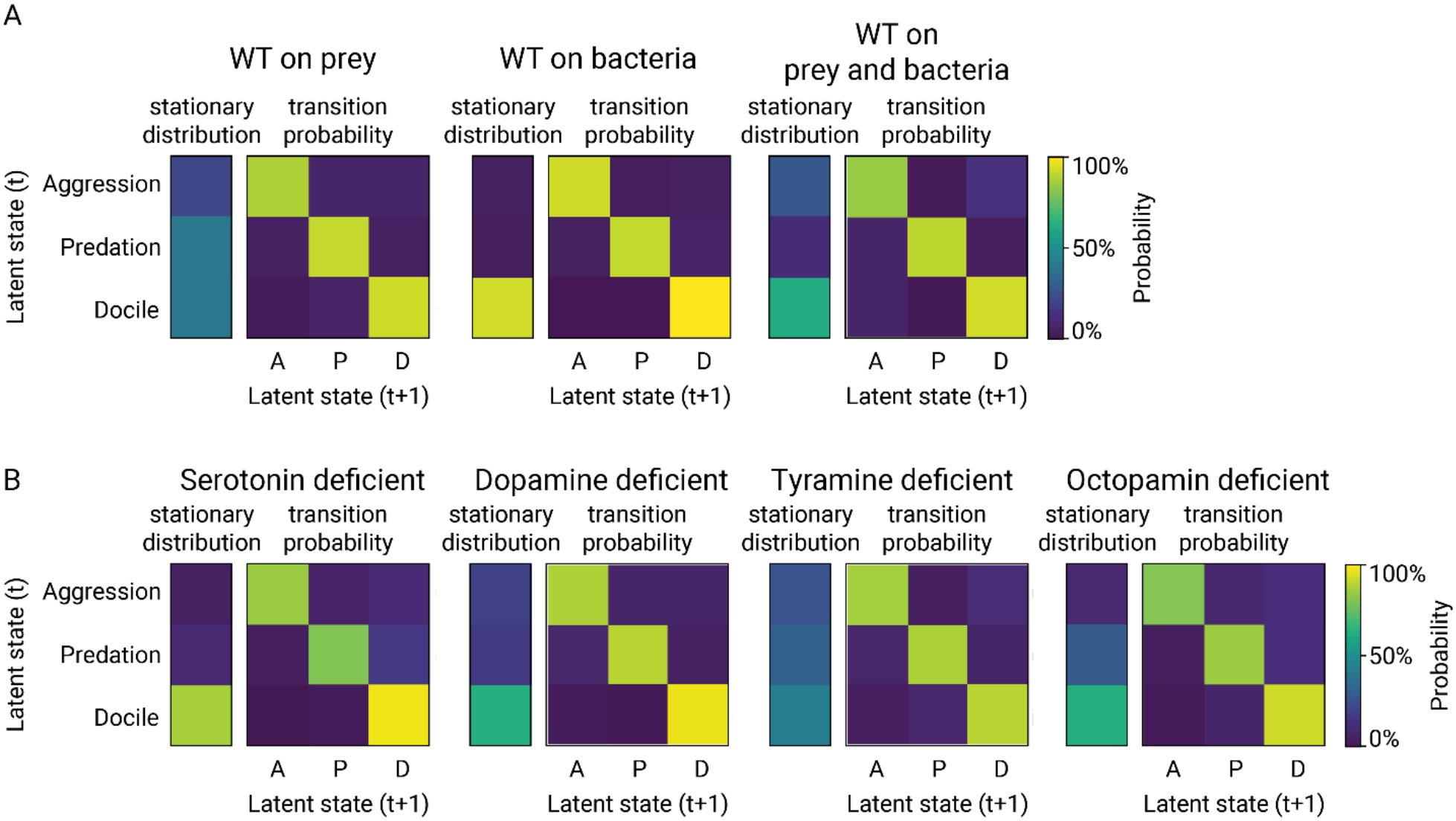
Stationary distribution, transition probability, matrices for the three-state model. Latent states: ‘Aggression’ (A), ‘Predation’ (P), ‘Docile’ (D). **(A)** for WT on *C. elegans* larvae (“prey”), on bacterial food (“bacteria”), or both (“prey and bacteria”). **(B)** for serotonin-, dopamine-, tyramine-, and octopamine-defective mutants on *C. elegans* larvae.

**Supplementary Figure 3:**
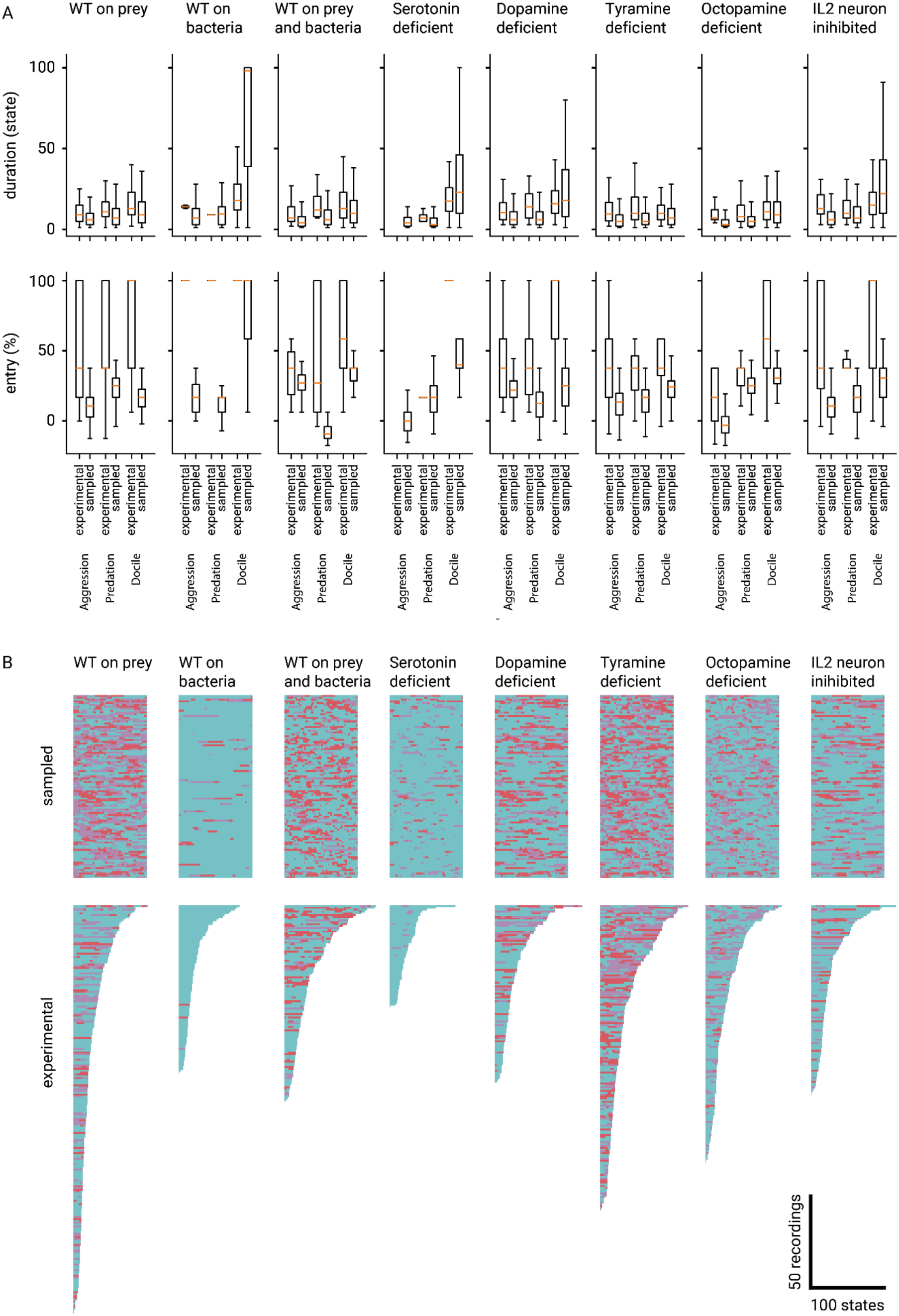
Comparison of latent states predicted from experimental data and sampled data for WT on *C. elegans* larvae (“prey”), on bacterial food (“bacteria”), or both (“prey and bacteria”) and for serotonin-, dopamine-, tyramine-, and octopamine-defective mutants and IL2 inhibited *P. pacificus* on *C. elegans* larvae. **(A)** Boxplots of latent state duration and entry probability for Aggression, Predation, Docile. **(B)** Stacked ethograms latent states for of sampled data and predicted from experimental data.

**Supplementary Figure 4:**
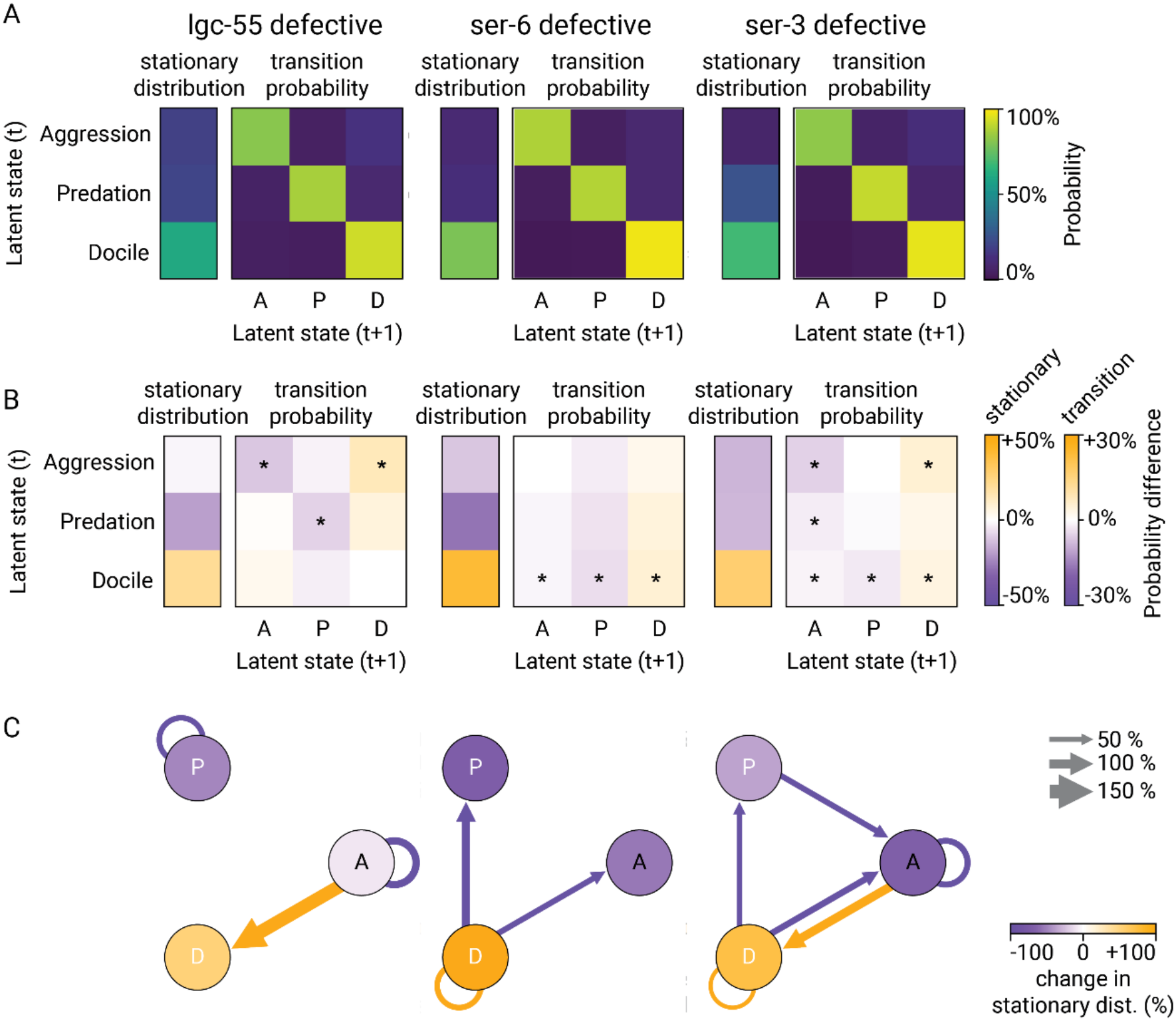
**(A)**Stationary distribution, transition probability, matrices for the three-state model. Latent states: ‘Aggression’ (A), ‘Predation’ (P), ‘Docile’ (D). for receptor mutants *lgc-55* (Tyramine receptor) *ser-6, ser-3* (Octopamine receptors) on *C. elegans* larvae. **(B)** Difference in stationary distribution (left) and transition probability (right) for each mutant, relative to wildtype on *C. elegans* larvae. Color scales as in Fig. 2, * indicate practically non-equivalent to zero according to ROPE, see Sup. Table. 2 for ROPE results. **(C)** State diagrams for each mutant. Node color indicates the percent change in stationary distribution relative to wildtype; arrow color indicates the percent change in transition probability; arrow width indicates the magnitude of this change, only arrows are shown that are practically non-equivalent to zero according to ROPE.

## Notes

https://keeper.mpdl.mpg.de/d/130f1bd3116b4a12a417/

https://github.com/scholz-lab/Predation_HMM

### Competing Interest Statement

The authors have declared no competing interest.

## References

Ashwood, ZC, Roy, NA, Stone, IR, The International Brain Laboratory, Urai, AE, Churchland, AK, Pouget, A, Pillow, JW. Mice alternate between discrete strategies during perceptual decision-making. Nat. Neurosci. 2022; 25: 201–212. doi:10.1038/s41593-021-01007-z.

Atanas, AA, Kim, J, Wang, Z, Bueno, E, Becker, M, Kang, D, Park, J, Kramer, TS, Wan, FK, Baskoylu, S, Dag, U, Kalogeropoulou, E, Gomes, MA, Estrem, C, Cohen, N, Mansinghka, VK, Flavell, SW. Brain-wide representations of behavior spanning multiple timescales and states in C. elegans. Cell 2023; 186: 4134–4151.e31. doi:10.1016/j.cell.2023.07.035.

Bargmann, CI. Beyond the connectome: How neuromodulators shape neural circuits. BioEssays 2012; 34: 458–465. doi:10.1002/bies.201100185.

Barkan, CL, Leininger, EC, Zornik, E. Everything in Modulation: Neuromodulators as Keys to Understanding Communication Dynamics. Integr. Comp. Biol. 2021; 61: 854–866. doi:10.1093/icb/icab102.

Bonnard, E, Liu, J, Zjacic, N, Alvarez, L, Scholz, M. Automatically tracking feeding behavior in populations of foraging C. elegans. eLife 2022; 11: e77252. doi:10.7554/eLife.77252.

Cermak, N, Yu, SK, Clark, R, Huang, Y-C, Baskoylu, SN, Flavell, SW. Whole-organism behavioral profiling reveals a role for dopamine in state-dependent motor program coupling in C. elegans. eLife 2020; 9: e57093. doi:10.7554/eLife.57093.

Cheriyamkunnel, SJ, Rose, S, Jacob, PF, Blackburn, LA, Glasgow, S, Moorse, J, Winstanley, M, Moynihan, PJ, Waddell, S, Rezaval, C. A neuronal mechanism controlling the choice between feeding and sexual behaviors in Drosophila. Curr. Biol. 2021; 31: 4231–4245.e4. doi:10.1016/j.cub.2021.07.029.

Devineni, AV, Scaplen, KM. Neural Circuits Underlying Behavioral Flexibility: Insights From Drosophila. Front. Behav. Neurosci. 2022; 15: doi:10.3389/fnbeh.2021.821680.

Diao, F, Elliott, AD, Diao, F, Shah, S, White, BH. Neuromodulatory connectivity defines the structure of a behavioral neural network. eLife 2017; 6: e29797. doi:10.7554/eLife.29797.

Dickinson, PS, Mecsas, C, Marder, E. Neuropeptide fusion of two motor-pattern generator circuits. Nature 1990; 344: 155–158. doi:10.1038/344155a0.

Eren, GG, Böger, L, Roca, M, Hiramatsu, F, Liu, J, Alvarez, L, Goetting, DL, Cockram, LA, Zorn, N, Han, Z, Okumura, M, Scholz, M, Lightfoot, JW. Predatory aggression evolved through adaptations to noradrenergic circuits. Nature 2026; doi:10.1038/s41586-025-10009-x.

Flavell, SW, Gogolla, N, Lovett-Barron, M, Zelikowsky, M. The emergence and influence of internal states. Neuron 2022; 110: 2545–2570. doi:10.1016/j.neuron.2022.04.030.

Flavell, SW, Pokala, N, Macosko, EZ, Albrecht, DR, Larsch, J, Bargmann, CI. Serotonin and the Neuropeptide PDF Initiate and Extend Opposing Behavioral States in C. Elegans. Cell 2013; 154: 1023–1035. doi:10.1016/j.cell.2013.08.001.

Gadenne, MJ, Hardege, I, Yemini, E, Suleski, D, Jaggers, P, Beets, I, Schafer, WR, Chew, YL. Neuropeptide signalling shapes feeding and reproductive behaviours in male *Caenorhabditis elegans*. Life Sci. Alliance 2022; 5: e202201420. doi:10.26508/lsa.202201420.

Gelman, A, Rubin, DB. Inference from Iterative Simulation Using Multiple Sequences. Stat. Sci. 1992; 7: doi:10.1214/ss/1177011136.

Giszter, SF. Motor primitives — new data and future questions. Curr. Opin. Neurobiol. 2015; 33: 156–165. doi:10.1016/j.conb.2015.04.004.

Goto, D, Rios, HML, Scholz, M, Vaikuntanathan, S. Neuromodulation-inspired gated associative memory networks: extended memory retrieval and emergent multistability. 2026

Huang, Y-C, Luo, J, Huang, W, Baker, CM, Gomes, MA, Meng, B, Byrne, AB, Flavell, SW. A single neuron in C. elegans orchestrates multiple motor outputs through parallel modes of transmission. Curr. Biol. 2023; S0960982223011685. doi:10.1016/j.cub.2023.08.088.

Ishita, Y, Chihara, T, Okumura, M. Different combinations of serotonin receptors regulate predatory and bacterial feeding behaviors in the nematode Pristionchus pacificus. G3 Genes Genomes Genet. 2021; 11: doi:10.1093/g3journal/jkab011.

Ji, N, Madan, GK, Fabre, GI, Dayan, A, Baker, CM, Kramer, TS, Nwabudike, I, Flavell, SW. A neural circuit for flexible control of persistent behavioral states. eLife 2021; 10: e62889. doi:10.7554/eLife.62889.

Kato, S, Kaplan, HS, Schrödel, T, Skora, S, Lindsay, TH, Yemini, E, Lockery, S, Zimmer, M. Global Brain Dynamics Embed the Motor Command Sequence of Caenorhabditis elegans. Cell 2015; 163: 656–669. doi:10.1016/j.cell.2015.09.034.

Katz, PS, Lillvis, JL. Reconciling the deep homology of neuromodulation with the evolution of behavior. Curr. Opin. Neurobiol. 2014; 29: 39–47. doi:10.1016/j.conb.2014.05.002.

Kruschke, JK. Rejecting or Accepting Parameter Values in Bayesian Estimation. Adv. Methods Pract. Psychol. Sci. 2018; 1: 270–280. doi:10.1177/2515245918771304.

Lee, KS, Iwanir, S, Kopito, RB, Scholz, M, Calarco, JA, Biron, D, Levine, E. Serotonin-dependent kinetics of feeding bursts underlie a graded response to food availability in C. elegans. Nat. Commun. 2017; 8: doi:10.1038/ncomms14221.

Li, X, Bucher, D, Nadim, F. Distinct Co-Modulation Rules of Synapses and Voltage-Gated Currents Coordinate Interactions of Multiple Neuromodulators. J. Neurosci. 2018; 38: 8549–8562. doi:10.1523/JNEUROSCI.1117-18.2018.

Marder, E. Neuromodulation of neuronal circuits: back to the future. Neuron 2012; 76: 1–11. doi:10.1016/j.neuron.2012.09.010.

Marder, E, Bucher, D. Understanding Circuit Dynamics Using the Stomatogastric Nervous System of Lobsters and Crabs. Annu. Rev. Physiol. 2007; 69: 291–316. doi:10.1146/annurev.physiol.69.031905.161516.

Marder, E, O’Leary, T, Shruti, S. Neuromodulation of Circuits with Variable Parameters: Single Neurons and Small Circuits Reveal Principles of State-Dependent and Robust Neuromodulation. Annu. Rev. Neurosci. 2014; 37: 329–346. doi:10.1146/annurev-neuro-071013-013958.

Marques, JC, Li, M, Schaak, D, Robson, DN, Li, JM. Internal state dynamics shape brainwide activity and foraging behaviour. Nature 2020; 577: 239–243. doi:10.1038/s41586-019-1858-z.

Moreno, E, Lightfoot, JW, Lenuzzi, M, Sommer, RJ. Cilia drive developmental plasticity and are essential for efficient prey detection in predatory nematodes. Proc. R. Soc. B Biol. Sci. 2019; 286: doi:10.1098/rspb.2019.1089.

Okumura, M, Wilecki, M, Sommer, RJ. Serotonin drives predatory feeding behavior via synchronous feeding rhythms in the nematode Pristionchus pacificus. G3 Genes Genomes Genet. 2017; 7: 3745–3755. doi:10.1534/g3.117.300263.

Oram, TB, Card, GM. Context-dependent control of behavior in *Drosophila*. Curr. Opin. Neurobiol. 2022; 73: 102523. doi:10.1016/j.conb.2022.02.003.

Oranth, A, Schultheis, C, Tolstenkov, O, Erbguth, K, Nagpal, J, Hain, D, Brauner, M, Wabnig, S, Steuer Costa, W, McWhirter, RD, Zels, S, Palumbos, S, Miller Iii, DM, Beets, I, Gottschalk, A. Food Sensation Modulates Locomotion by Dopamine and Neuropeptide Signaling in a Distributed Neuronal Network. Neuron 2018; 100: 1414–1428.e10. doi:10.1016/j.neuron.2018.10.024.

Phan, D, Pradhan, N, Jankowiak, M. Composable Effects for Flexible and Accelerated Probabilistic Programming in NumPyro. 2019

Quach, KT, Chalasani, SH. Flexible reprogramming of Pristionchus pacificus motivation for attacking Caenorhabditis elegans in predator-prey competition. Curr. Biol. 2022; 32: 1675–1688.e7. doi:10.1016/j.cub.2022.02.033.

Rabiner, LR. A tutorial on hidden Markov models and selected applications in speech recognition. Proc. IEEE 1989; 77: 257–286. doi:10.1109/5.18626.

Ramahefarivo, E, Böger, L, Saichol, T, Shomali, B, Alvarez, L, Scholz, M. A modular multi-color fluorescence microscope for simultaneous tracking of cellular activity and behavior. Nat. Commun. 2026; 17: 4412. doi:10.1038/s41467-026-72710-3.

Ramesan, G, Nandan, A, Koch, D, Koseska, A. Near-critical slow dynamics enable flexible temporal computations and generalization. 2026

Ripoll-Sánchez, L, Watteyne, J, Sun, H, Fernandez, R, Taylor, SR, Weinreb, A, Bentley, BL, Hammarlund, M, Miller, DM, Hobert, O, Beets, I, Vértes, PE, Schafer, WR. The neuropeptidergic connectome of C. elegans. Neuron 2023; 111: 3570–3589.e5. doi:10.1016/j.neuron.2023.09.043.

Roberts, GO, Tweedie, RL. Exponential Convergence of Langevin Distributions and Their Discrete Approximations. Bernoulli 1996; 2: 341. doi:10.2307/3318418.

Roberts, RJV, Pop, S, Prieto-Godino, LL. Evolution of central neural circuits: state of the art and perspectives. Nat. Rev. Neurosci. 2022; 23: 725–743. doi:10.1038/s41583-022-00644-y.

Roca, M, Eren, GG, Böger, L, Didenko, O, Lo, W-S, Scholz, M, Lightfoot, JW. Evolution of sensory systems underlies the emergence of predatory feeding behaviors in nematodes. Proc. Natl. Acad. Sci. 2026; 123: e2514172123. doi:10.1073/pnas.2514172123.

Safaie, M, Chang, JC, Park, J, Miller, LE, Dudman, JT, Perich, MG, Gallego, JA. Preserved neural dynamics across animals performing similar behaviour. Nature 2023; 623: 765–771. doi:10.1038/s41586-023-06714-0.

Salvan, P, Fonseca, M, Winkler, AM, Beauchamp, A, Lerch, JP, Johansen-Berg, H. Serotonin regulation of behavior via large-scale neuromodulation of serotonin receptor networks. Nat. Neurosci. 2023; 26: 53–63. doi:10.1038/s41593-022-01213-3.

Sawin, ER, Ranganathan, R, Horvitz, HR. C. elegans Locomotory Rate Is Modulated by the Environment through a Dopaminergic Pathway and by Experience through a Serotonergic Pathway. Neuron 2000; 26: 619–631. doi:10.1016/S0896-6273(00)81199-X.

Song, B, Avery, L. Serotonin Activates Overall Feeding by Activating Two Separate Neural Pathways in Caenorhabditis elegans. J. Neurosci. 2012; 32: 1920–1931. doi:10.1523/JNEUROSCI.2064-11.2012.

Srinivasan, S, Sadegh, L, Elle, IC, Christensen, AGL, Faergeman, NJ, Ashrafi, K. Serotonin Regulates C. elegans Fat and Feeding through Independent Molecular Mechanisms. Cell Metab. 2008; 7: 533–544. doi:10.1016/j.cmet.2008.04.012.

Stern, S, Kirst, C, Bargmann, CI. Neuromodulatory Control of Long-Term Behavioral Patterns and Individuality across Development. Cell 2017; 171: 1649–1662.e10. doi:10.1016/j.cell.2017.10.041.

Sternson, SM. Exploring internal state-coding across the rodent brain. Curr. Opin. Neurobiol. 2020; 65: 20–26. doi:10.1016/j.conb.2020.08.009.

TensorFlow Developers. TensorFlow. 2026

Toker, IA, Ripoll-Sánchez, L, Geiger, LT, Sussfeld, A, Saini, KS, Beets, I, Vértes, PE, Schafer, WR, Ben-David, E, Hobert, O. Divergence in neuronal signaling pathways despite conserved neuronal identity among Caenorhabditis species. Curr. Biol. 2025; 35: 2927–2945.e7. doi:10.1016/j.cub.2025.05.036.

van Breugel, F, Huda, A, Dickinson, MH. Distinct activity-gated pathways mediate attraction and aversion to CO2 in Drosophila. Nature 2018; 564: 420–424. doi:10.1038/s41586-018-0732-8.

Versteijnen, ML, Heimel, JA. Interpreting neural and behavioral data using Hidden Markov Models. Brain Res. 2026; 150468. doi:10.1016/j.brainres.2026.150468.

Vogt, K. Towards a functional connectome in Drosophila. J. Neurogenet. 2020; 34: 156–161. doi:10.1080/01677063.2020.1712598.

Watanabe, S. Asymptotic Equivalence of Bayes Cross Validation and Widely Applicable Information Criterion in Singular Learning Theory. 2010

Weinreb, C, Kannan, LT, Newman-Boulle, A, Sainburg, T, Gillis, WF, Plotnikoff, A, Makowska, S, Pearl, JE, Osman, MAM, Linderman, SW, Datta, SR. Spontaneous behavior is a succession of self-directed tasks. Neuron 2026; 114: 922–937.e12. doi:10.1016/j.neuron.2025.11.021.

Wilecki, M, Lightfoot, JW, Susoy, V, Sommer, RJ. Predatory feeding behaviour in Pristionchus nematodes is dependent on phenotypic plasticity and induced by serotonin. J. Exp. Biol. 2015; 218: 1306–1313. doi:10.1242/jeb.118620.

